# Non-apoptotic Cell Death Caused by Inhibition of Serum Starvation Induced Autophagic Initiation in miR-20a overexpressing Breast Cancer Cell-line MCF-7

**DOI:** 10.64898/2026.12.04.771542

**Authors:** Somdatta Ghosh, Paromita Banerjee, Soumasree De, Sumita Sengupta (Bandyopadhyay)

## Abstract

Autophagy is a tightly regulated process that can get rapidly induced under stress like, nutrient deprivation, hypoxia or growth factor withdrawal; therefore its deregulation has been implicated in cancer progression. This study aims to establish the mechanism of induction of non-apoptotic cell death caused by inhibition of serum starvation induced autophagy initiation machinery through overexpression of miR-20a in the breast cancer cell, MCF-7. *In silico* analysis revealed the presence of miR-20a targets on the 3′UTRs of multiple genes involved in autophagy initiation and thus simultaneously suppresses them *e.g.ATG16L, FIP200, BECLIN1, PTEN* including newly validated *ATG14L* and *ULK1,* likely through directly interacting with their 3’UTR, thereby preventing the cytoprotective autophagic response during nutrient deprivation. Additionally, miR-20a overexpression during serum starvation significantly caused induction in endoplasmic reticulum (ER) stress as evident from increased accumulation of ubiquitinated proteins and elevated expression of ER-stress markers. This proteotoxicity drives reduced cell viability leading predominantly to non-apoptotic cell death. Collectively, these findings reveal that under nutrient deprived condition autophagy which acts as a compensatory mechanism against starvation-induced stress gets inhibited by overexpression of miR-20a, thus accumulation of toxic protein aggregates heightens ER-stress, which ultimately overwhelming the cellular adaptive responses leads to non-apoptotic cell death.

## Introduction

Cellular autophagy is a ubiquitous self-regulatory process responsible for regulating the fundamental metabolic functions inside the cell and homeostasis preservation [1, 2]. Increased autophagy in nutrient deprived or growth factor withdrawn cells allows cell survival whereas excessive autophagic activity or inhibition can cause cellular death [3, 4]. Malfunctioning autophagy leads to varied diseases, namely, aging, cancer, neurodegenerative disorders, muscular disorders, heart disease and lysosomal disorders [5, 6]. In cancer cells, autophagy serves a dual role by promoting cancer-cell proliferation and growth which facilitate tumorigenesis [7], whereas, it can also inhibit cancer-cell survival leading to cell death [8]. Autophagy can be induced naturally by serum starvation or by various drug treatments [9]. The process of autophagy, starting from induction, nucleation of autophagic vesicles followed by expansion and fusion with lysosomes, breakdown and recycling is regulated by a group of evolutionarily conserved *ATG* genes in a coordinated manner [9–11]. Although more than 30 *ATG* genes were initially characterized in yeast, a core subset, including *ATG1/ULK1, ATG5, ATG6/BECLIN1, ATG7, ATG12, ATG14L, ATG16L etc.* remain functionally conserved in mammals [2, 10]. Other than *ATG* genes, there are several important players that are involved in different stages of autophagy, *e.g.* PTEN, PIK3C3, AMPK, UVRAG, P62 *etc* [9,11].

miRNAs are ∼22nucleotide long phylogenetically conserved regulatory molecules, play critical roles in gene silencing at post-transcriptional and translational level in plants, animals and in some viruses [12]. Deregulation of miRNAs is also involved in a wide spectrum of diseases [13]. For example, more than half of miRNA genes are located at cancer-associated genomic regions and are often aberrantly expressed in human cancers [14]. miRNAs participating in autophagy have been associated with certain diseases including cancers, cardiac pathologies, Crohn disease *etc.* [15,16]. As for example, miR-30a negatively regulates *BECLIN1* both at the mRNA and protein level in human breast, lung and glioma cancer cell lines leading to the *BECN1*-dependent suppression of autophagic activity [17]. miR-21, miR-26b and miR-214 were shown to have a vital role in autophagy by targeting PTEN through inhibition of the PI3K-AKT-mTOR pathway [18, 19], miR-133a-3p, miR-244-3p and miR-409-3p target FIP200 and ATG13 thereby blocking autophagy [20], similarly, miR-129-5p and miR-152 fine-tune autophagy by targeting ATG14 and further affects the PI3K/AKT/mTOR signal pathway [21]. Moreover, miR-21, miR-25, miR-290-295 cluster and miR-26b interact with the ULK1 complex and further interrupt autophagy initiation in number of cancers [19]. miR-20a targets ATG7 and ATG16L1 leading to inhibition of autophagic process in macrophage cells [22].

Autophagy-lysosomal pathway and ubiquitin-proteasome pathway are the two interconnected systems that work as main cellular pathways that eliminate misfolded or damaged proteinsin a coordinated manner [23, 24]. Defect in any of these pathways can cause accumulation of misfolded or damaged proteins which lead to cellular proteotoxicity [25]. Rapid production of proteins is one of the characteristics in cancer cells which often lead to misfolding [26]. Disruption in these degradation machineries inhibit either of these pathways, thus, overwhelm the cancer cell’s ability to cope with proteotoxic stress, potentially leading to cell death due to heightened unfolded protein response (UPR) and ER-stress [27,28].

In this article, we investigate the mechanistic role of miR-20a, an important member of 17-92 miRNA family involved in inhibition of serum starvation induced canonical autophagy and its contribution to non-apoptotic cell death in the human breast cancer cell line MCF7. By delineating the molecular interactions between miR-20a, autophagy initiation genes, we aim to uncover a previously uncharacterized regulatory axis that governs cell fate of the breast cancer cell line, MCF-7 in starvation-induced autophagy.

## Materials and Methods

1. **Cell culture.** Human epithelial breast carcinoma cell-line, MCF-7 was obtained from National Centre for Cell Science, Pune, India. Cells were maintained in DMEM media containing high glucose, 10% Fetal Bovine Serum, Penicilin (100 IU/ml), Amphotericin-B and Streptomycin (100 μg/ml). 1X Trypsin–EDTA solution (HiMedia, India) was used for cell harvesting and passaging. Serum starvation condition was obtained as mentioned in [29].
2. **Cloning.** 3’UTR of ATG14L and ULK1 were amplified from cDNA obtained from MCF-7 cells using ATG14L-Fwd, ATG-14L-Rev (5’-GCAGCGCAGATCCTTACGGCT-3’ / 5’-GGCTGCTCTCAAACTCCTGACC-3’) and ULK1-Fwd and ULK1-Rev (5’-CGAGATACCCACCCAGCT-3’ / 5’-CCTGGCATGTGTCTGCATA-3’) primer pairs. The amplified region was cloned into T-vector pMD-20 (Takara Bio INC) producing pM-ATG14L and pM-ULK1 plasmid followed by digesting it with EcoRI/BamHI. The double digested products were further cloned into EcoRI/BamHI digested pEGFPC1 vector to generate pEATG14L and pEULK1. pC-miR-20a-S was obtained as pre-cloned plasmid as mentioned in [30].
3. **Transfection.** MCF-7 cells were seeded in 35mm plate (0.2 × 10^6^ cells/2ml media) and 60 mm plate (0.4 × 10^6^ cells/4ml media) followed by transfection with 15 μg of each plasmid (pC-empty, pC-miR-20a-S and non-specific micro-RNA/NS-miR) using calcium phosphate method. For reporter assay, cells were co-transfected with either pE-ATG14L or pE-ULK1 plasmid (7.5 μg DNA added for each plasmid) in combination with pre-miR-20a-S or empty vector. pCDNA3.1(+) and pEGFPC1 were taken as empty vector control.
4. **RNA extraction, cDNA synthesis and Real Time PCR.** RNA extraction from cells harvested in Trizol, and cDNA preparation was carried out following previous methods [29]. Quantitative RT-PCR for GFP using GFP-Fwd and GFP-Rev primer pairs was performed using EvaGreen qPCR kit (Applied Biological Materials Inc, Canada) in DNA thermal cycler (Step One Plus System, AppliedBiosystems). *Neomycin* mRNA and β*-actin* mRNA levels served as transfection control and internal control respectively. ΔΔCtmethod was used for analysis of relative gene expression.
5. **RNA-Protein Co-Immunoprecipitation.** RNA–protein co-immunoprecipitation was carried out as illustrated by Niranjana kumari et al [31] with slight modifications. Briefly, empty vector transfected serum starved and pC-miR-20a-S transfected serum starved cells were harvested and suspended in 10 ml of PBS followed by cross-linking with 0.1% (v/v) formaldehyde then quenched using 0.25 M Glycine (pH 7.0). The cells were harvested by centrifugation, washed twice with chilled PBS. RIPA buffer (50 mMTris–HCl pH 7.5, 1% NP-40, 0.05% SDS, 1mM EDTA pH 8.0, 150mMNaCl) containing protease inhibitor was used to resuspend fixed cells. After sonication, the cell lysate was incubated with proteinA/G-sepharose beads for pre-clearing to remove any non-specific interaction between beads and cell lysate. RIPA buffer containing RNase and proteinase inhibitors diluted the pre-cleared supernatant. It was mixed with 20μl of protein A/G-sepharose beads pre-incubated for 1h with 4μg of monoclonal anti-eIF2C2 (Ago 2) and normal mouse IgG antibodies (negative antibody control) and incubated for 2h in shaking condition at 4°C. The beads were washed with RIPA buffer, resuspended and incubated at 70°C for 45 min for reverse cross-linking. From one part of the immunoprecipitated sample, RNA was extracted using Trizol reagent, reverse transcribed and amplified by semi-quantitative PCR for observing mRNA levels of ATG16L, ATG14L, PTEN, ULK1, FIP200, BECLIN1 and β-actin. The other part of immunoprecipitated sample was subjected to Western blotting.
6. **Western Blotting.** Whole cell extracts of transfected and starved MCF-7 cells were prepared and western blots were performed as mentioned in [30]. Blots were incubated with anti-LC3, anti-argonaute-2, anti-ubiquitin, anti-calnexin, anti-GRP-78/BiP, anti-β-Actin primary antibodies followed by incubation with respective HRP tagged secondary antibodies. Blots were visualized by using Luminol reagents (SigmaAldrich, United States) and exposed to X-ray films.
7. **In silico studies.** 3’ UTR of ATG14L and ULK1 was scanned for putative miRNA target sites using public web-based miRNA target prediction software Target Scan Human 6.2 and MirDB to identify a mature hsa-miR-20a common binding site. A cross-species conservation was also studied for the seed sequence of miR-20a in ATG14L and ULK1 3′UTRs among the vertebrates.
8. **Detection of autophagic vacuoles by confocal microscope** MCF-7 cells were stably transfected with ptfLC3 vectors (Addgene,MA, USA) and single colony (expressing both gfp and rfp) was isolated by limiting dilution in 96-well plates and were maintained in individual flasks in presence of G418 50 μg/ml. MCF-ptfLC3 cells transfected with pCDNA, pC-miR-20aS and NS-miR vector were fixed with 4% p-formaldehyde under serum starved and non-starved conditions (control). The cells were permeabilized with 0.1% TritonX 100 for 10 mins and were visualized by Olympus confocal laser scanning microscope (IX81) at 40× magnification by mounting with n-propyl galate.
9. **Statistical analysis** All graphs were generated in Microsoft Office Excel 2010 (Microsoft Corporation, Washington, USA). Error bars and statistical significance calculation was performed as mentioned previously [30].

## Results

### Overexpression of miR-20a inhibits induction of starvation-induced autophagy in MCF-7 cells

Serum starvation (0.5% FBS) induces canonical autophagy in MCF-7 cells, characterized by increased LC3B-I to LC3B-II conversion. Immune-blot (Fig 1.A) showing increased LC3B-I to LC3B-II conversion in pC-empty (control) and pC-NS-miR (non-specific miRNA control) transfected serum starved MCF7 cells indicating induction of canonical autophagy; whereas, in pC-miR-20a transfected serum starved cells no conversion of LC3BI to LC3BII was observed, demonstrating hindrance of autophagic process by overexpression of miR-20a. Further microscopic observation of MCF7-pTFLC3 cells transfected with pC-empty, pC-miR-20a or pC-NS-miR was performed.MCF7-pTFLC3 cells expressing RFP-GFP-LC3 fusion proteins give yellow signal in autophagosomes (neutral pH) and red in autolysosomes (acidic pH) [29]. MCF-7-ptfLC3 cells showed diffused green signal in control cells (w/o serum starvation) due to the absence of autophagic vacuoles (Fig 1.B). Whereas, pC-empty and pC-NS-miR transfected serum starved MCF-7-ptfLC3 cells showed mostly red with few yellow puncta representing structures of autolysosomes and autophagosomal bodies indicating increased autophagic flux in nutrient limited condition. However, the fascinating observation was found in serum starved miR-20a transfected MCF7-pTFLC3 cells which showed only diffused green fluorescence without yellow or red signal, indicating no autophagic activity. This result elicited that over expressed hsa-miR-20a hindered serum starvation induced canonical autophagy and that led us to explore the reason behind these observations.

**Figure 1.**
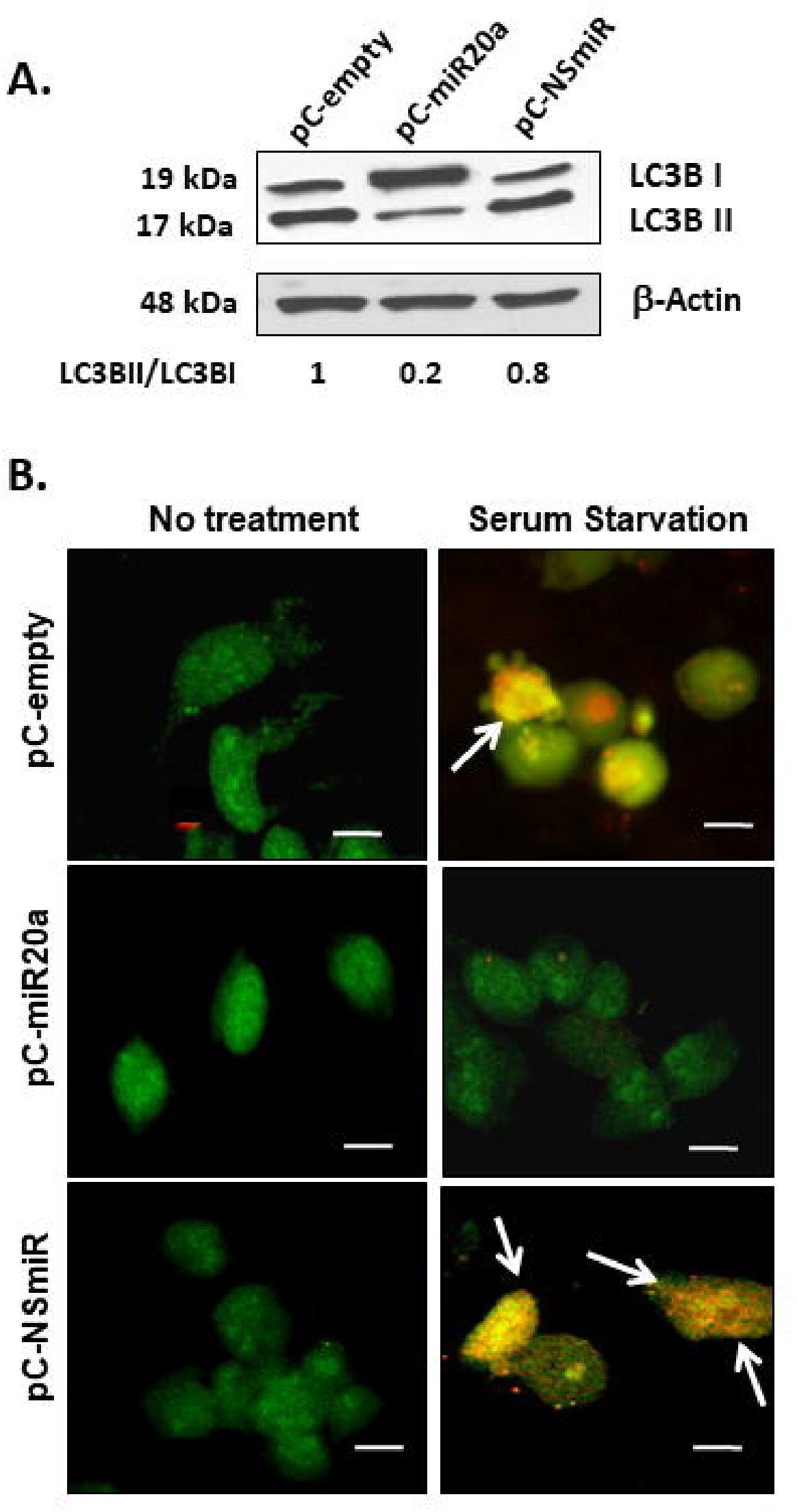
Effect of miR-20a overexpression during serum starvation induced autophagy. (A) Cell extract (40 μg) from MCF-7 cells transfected with pC-empty, pC-miR-20a and pC-NS-miR constructs for 48 h, followed by serum starvation (0.5% FBS) for 18 h were resolved in 14% SDS-PAGE and probed with anti-LC3B antibody and anti β-Actin antibody (loading control). (B) MCF-7ptfLC3 cells were visualized under confocal microscope after transfection with pC-empty, pC-miR-20a and pC-NS-miR constructs and with or without serum starvation.

### miR-20a directly binds to the 3′UTRs of autophagy initiation genes contributes to the inhibition of autophagy

An elaborate literature survey and *in silico* study using Target Scan Human Version (Release 7.2) and MiRDB (Fig 2.A) illustrated that out of the autophagy initiation genes that are involved in serum starvation induced autophagy, only *ATG16L*, *ATG14L*, *ULK1*, *BECLIN1*, *FIP200*, and *PTEN* have a complementary sequence of miR-17-92 family in their 3’UTRs. The complementary seed sequence was found to be highly conserved among species, affirming a high probability of binding of members of miR-17-92 family to 3’UTR of these genes (Fig 2.A).To ascertain the role of these six autophagy genes (*ATG16L, ATG14L, ULK1, BECN1, FIP200*, and *PTEN*) in initiation and also in miR20a mediated inhibition of autophagy, expressions (mRNA) were measured under four conditions: 1. Control (cells transfected with pC-empty); 2. Cells transfected with pC-miR-20a (pC-miR-20a); 3. Cells transfected with pC-empty followed by serum starvation (pC-empty with SS); and 4. Cells transfected with pC-miR-20a followed by serum starvation (pC-miR-20a with SS). It was found that during serum starvation, the expression of all the six genes was significantly upregulated as compared to their controls (condition 3 *vs.* 1), whereas, the serum starved cells when transfected with pC-miR-20a (instead of pC-empty), the reduction in expression of those genes (condition 4 compared to 3) were noteworthy. However, change in the level of these genes were not significant when transfected with pC-miR-20a alone. This result clearly stated that the initiation genes were highly expressed during serum starvation, but were reduced in presence of overexpressed miR-20a (Fig2.B).

**Figure 2.**
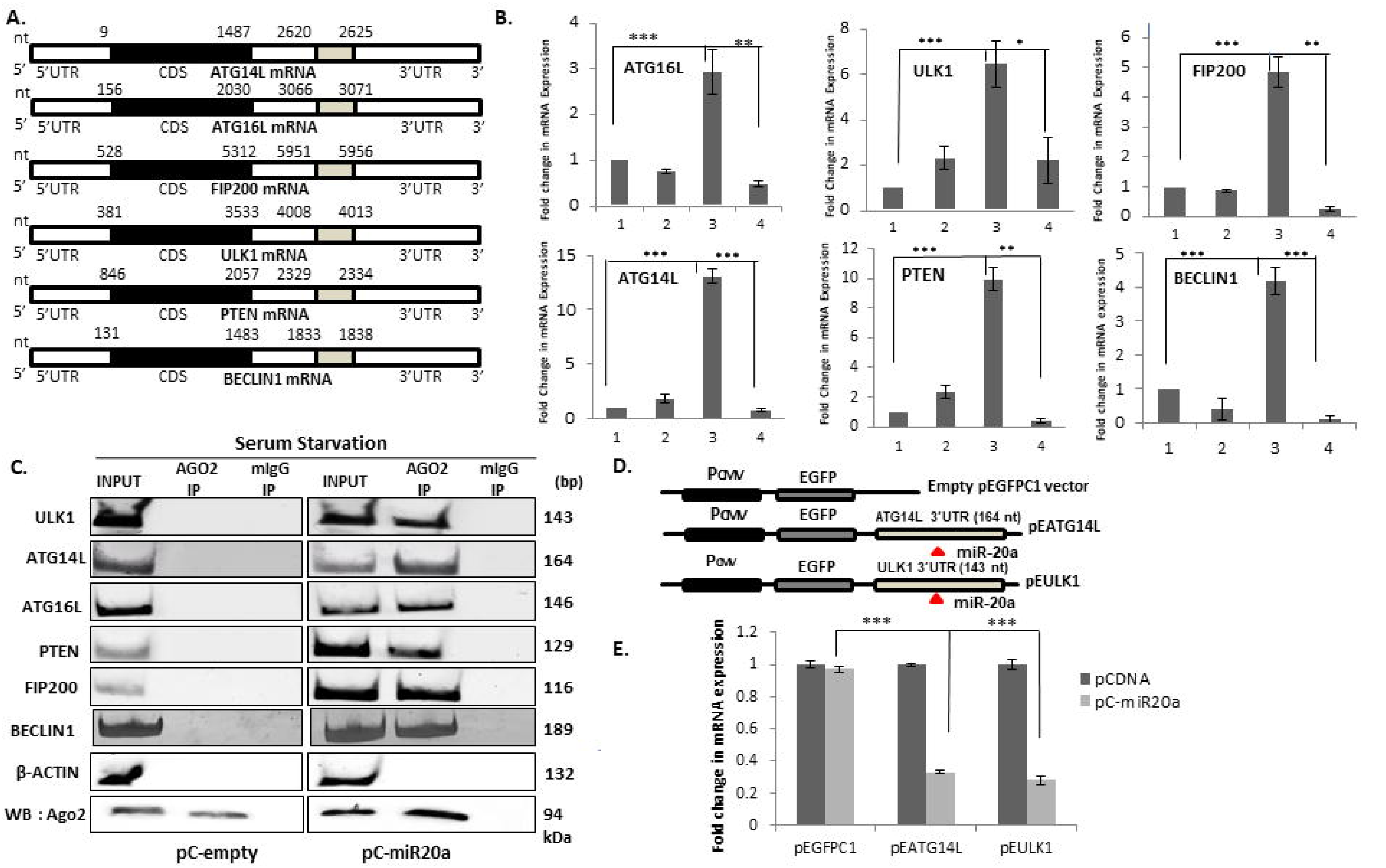
miR-20a downregulates ATG14L and ULK1 by directly binding to the 3’UTR. (A) Schematic representation showing the *in silico* search for the seed sequence of miR-20a in 3′UTR of *ATG14L, ATG16L, FIP200, ULK1, PTEN and BECLIN1* mRNA; (B) mRNA levels of *ATG14L, ATG16L, FIP200, ULK1, PTEN and BECLIN1* were measured by RT-qPCR using specific primer pair in MCF7 cells under four conditions: 1. Control (transfected with pC-empty construct); 2. Cells transfected with pC-miR-20a construct (pC-miR-20a); 3. Cells transfected with pC-empty construct followed by serum starvation (pC-empty with SS); and 4.Cells transfected with pC-miR-20a construct followed by serum starvation (pC-miR-20a with SS). The relative expressions were calculated by ΔΔCt method and normalized with β-actin mRNA. Data are means of three independent experiments and presented as mean ± SEM where NS indicates (P > .05), * is (P ≤ .05), ** is (P ≤ .01) and *** is (P ≤ .001); (C) PCR products obtained by semiquantitative PCR using ATG14L, ATG16L, FIP200, ULK1, PTEN, BECLIN1 and β-actin specific primers from chemically cross-linked RNA–protein complex IP with Ago2 or IgG antibodies from pC-empty and pC-miR-20a transfected serum starved MCF-7 cells separated on 6% native PAGE. Western Blot of immunoprecipitated sample with anti-Ago2 antibody. (D) Schematic representation of cloning strategy showing empty vector PEGFPC1 without any insert, 164 and 143 base pair residues of wild type ATG14L and ULK1 3′UTR containing the miR-20a seed region cloned downstream of GFP in pEGFPC1 to yield pE-ATG14L and pE-ULK1 respectively by using EcoRI and BamHI double digestion. (E) Reporter assay for miR-20a binding site on 3′-UTR of ATG14L and ULK1 mRNA. MCF-7 cells were transfected with pE-ATG14L and pE-ULK1 constructs with or without pC-miR-20a. Graph displaying the relative expression of gfp (reporter) normalized to Neomycin was calculated by ΔΔCt method. Columns represent as mean ± SEM where NS indicates (P > .05), * is (P ≤ .05), ** is (P ≤ .01) and *** is (P ≤ .001).

Fig 2.C exhibited the RNA-protein Co-IP assay performed with anti-Ago2 antibody using serum starved MCF7 cells transfected with pC-empty and pC-miR-20a where it showed the presence of *ATG16L*, *ATG14L*, *ULK1*, *FIP200*, *BECLIN 1* and *PTEN* mRNA in the immunoprecipitate pulled down by anti-Ago2 antibody in the pC-miR-20a transfected condition only. In the input (positive IP control) presence of a band and in normal mouse IgG (negative IP control) absence of band in the corresponding position was observed. Western blot with Ago2 antibody confirmed the success of Ago2 pull down.

To investigate whether miR-20a binds to the autophagy initiation genes and thus modulate their mRNA levels, *gfp* reporter assay was performed. For this purpose, a stretch of 164 bp and 143 bp from the 3’UTR of *ATG14L* and *ULK1* respectively, spanning the miR-20a seed region were cloned at the 3’-end of *gfp* reporter gene of recombinant pE-GFPC1 vector to yield pE-ATG14L and pE-ULK1 (Fig 2.D). MCF7 cells were co-transfected with either pE-GFPC1 (empty vector) or pE-ATG14L or pE-ULK1 vectors with or without over-expression of miR-20a. The result indicated that *gfp* (reporter) level underwent a drastic reduction when transfected with pEATG14L or pEULK1 along with over-expression of miR-20a as compared to the cells where hsa-miR-20a was not over-expressed (Fig 2.E). This result clearly established that miR-20a directly binds to *ATG14L* and *ULK1 3’UTR* and could attenuate their expressions.

### miR-20a mediate autophagic inhibition leading to cellular death

Previous reports and above-mentioned results (Fig 2) led us to speculate that attenuation of autophagy initiation genes by overexpression of miR-20a could cause the inhibition of autophagy under serum starved condition.The cellular autophagic flux was measured by analysing the level of an autophagic substrate key protein P62/SQSTM1.The previous four conditions were reserved (pC-empty, pC-miR-20a, pC-empty with SS and pC-miR-20a with SS) to check the P62 expression. Fig 3.A showed almost same P62 expression in pC-empty, pC-miR-20a and pC-miR-20a with SS conditions. However, in pC-empty with SS condition, the level of P62 was markedly reduced.

**Figure 3.**
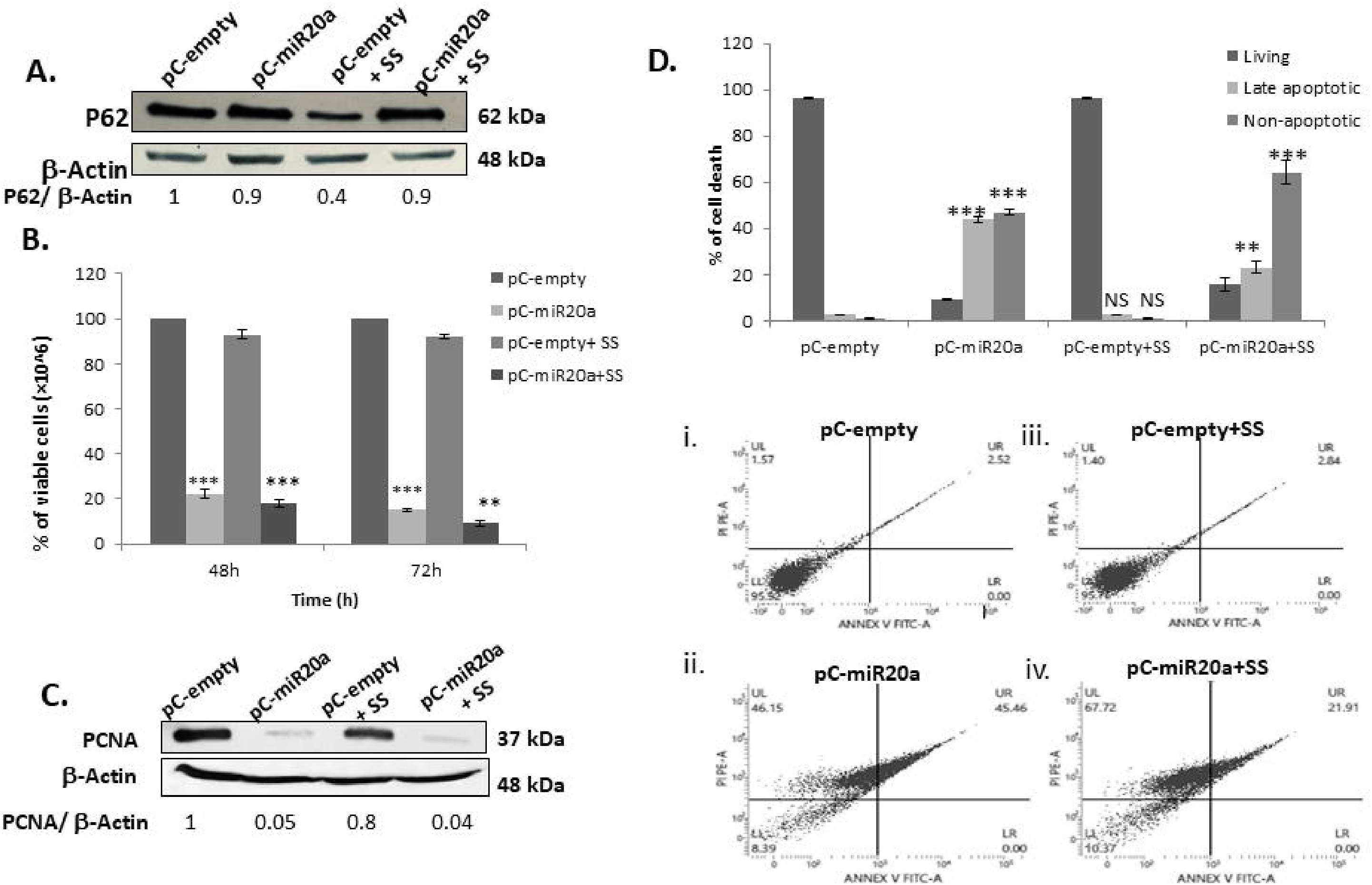
Inhibition of serum starvation induced autophagy by miR-20a leads to cellular death. (A) Western blot showing P62 protein level during serum starvation induced autophagy where cellular proteins (30 µg) were taken from MCF-7 cells kept in previous four conditions (pC-empty, pC-miR-20a, pC-empty with SS and pC-miR-20a with SS), resolved in 10% SDS-PAGE and blotted with P62 specific primary antibody and re-probed with anti β-Actin antibody (loading control). (B) MCF-7 cells in previous four conditions were taken to perform trypan blue dye exclusion test at specified time intervals of 48 h and 72 h post-transfection. The number of viable cells was counted under 20X magnification at phase contrast microscope. Data are means of three independent experiments and presented as mean ± SEM where NS indicates (P > .05), * is (P ≤ .05), ** is (P ≤ .01) and *** is (P ≤ .001). (C) Western blot showing PCNA protein level where 30 µg cellular proteins were taken from MCF-7 cells kept in previous four conditions and resolved in 10% SDS-PAGE and blotted with PCNA specific primary antibody and β-Actin antibody (loading control). (D) MCF-7 cells were transfected with pC-empty, pC-miR-20a, pC-empty followed by serum starvation and pC-miR-20a with followed by serum starvation and analysed through FACS after staining with propidium iodide and Annexin-V after 48 h of transfection and 18 h of serum starvation (in the case of pC-empty+SS and pC-miR-20a+SS). Upper panel: Columns represented percentage of cells in living, late apoptotic and non-apoptotic phase. All data are means of three independent experiments and presented as mean ± SEM where NS indicates (P > .05), * is (P ≤ .05), ** is (P ≤ .01) and *** is (P ≤ .001). Lower panel: FACS image representing one independent experiment.

Now the question that intrigued us is what happens to the serum starved MCF-7 cells where autophagy is inhibited by overexpression of miR-20a. Trypan blue dye exclusion assay with the same experimental conditions revealed that more than 90% cells are surviving in serum starved condition, whereas, the viability of miR-20a overexpressed cells with or without serum starvation reduced to less than ∼20% (for 48h) and less than ∼10% (for 72h) (Fig3.B). PCNA or proliferating cell nuclear antigen is a cell proliferation marker which is directly proportional to the rate of proliferation. PCNA was found to be downregulated in both miR-20a overexpressed and miR-20a overexpressed serum starved cells (Fig 3.C).To differentiate stages of cell death mode, MCF7 cells in four different conditions (as mentioned earlier) were subjected to FACS analysis after double staining with Annexin V and PI. The results shown in fig. 3.D indicated that around 95% cells are living in both pC-Empty, pC-Empty with SS condition. Overexpression of miR-20a in MCF7 cells caused about 91% cell death including both apoptotic (44%; second and third quadrant) and non-apoptotic pathways (47%; fourth quadrant). But, when these miR-20a overexpressed cells were serum starved, 18% are having apoptotic death and 68% non-apoptotic death, hence, the mode of cell death has been shifted majorly towards non-apoptotic when miR20a overexpressing cells were serum starved.

### miR-20a induces ER stress in MCF7 cells

To find out the mechanism behind shifting towards non-apoptotic cell death by inhibition of autophagy,the intracellular accumulation of misfolded proteins was measured. The accumulation of misfolded proteins correlates with activation of unfolded protein response (UPR). Increase in ubiquitinated proteins (Fig 4.Ai) was observed in serum starved miR-20a overexpressed MCF-7 cells only, whereas, elevated level of the chaperone protein calnexin (Fig 4.Aii) was found in both starved and control cells overexpressing miR-20a. Misfolded proteins within the ER elicited ER stress causing changes in the expression levels of ER stress related proteins like GRP78/Bip and CHOP as shown in Fig. 4.B. The marked elevation in the levels of these proteins led to activation of UPR cascade that induces cleavage of XBP-1 mRNA which in turn produces spliced XBP1 protein by translation of the spliced XBP-1 mRNA. The spliced form of XBP-1 mRNA (*i.e.*XBP-1s) was clearly detectable in serum starved miR-20a overexpressed cells (Fig 4.C). Thus, all these results collectively indicate inhibition of autophagy due to abundance of miR-20a in MCF-7 cells additional serum starvation triggers ER stress causing cell death more through non-apoptotic pathway.

**Figure 4.**
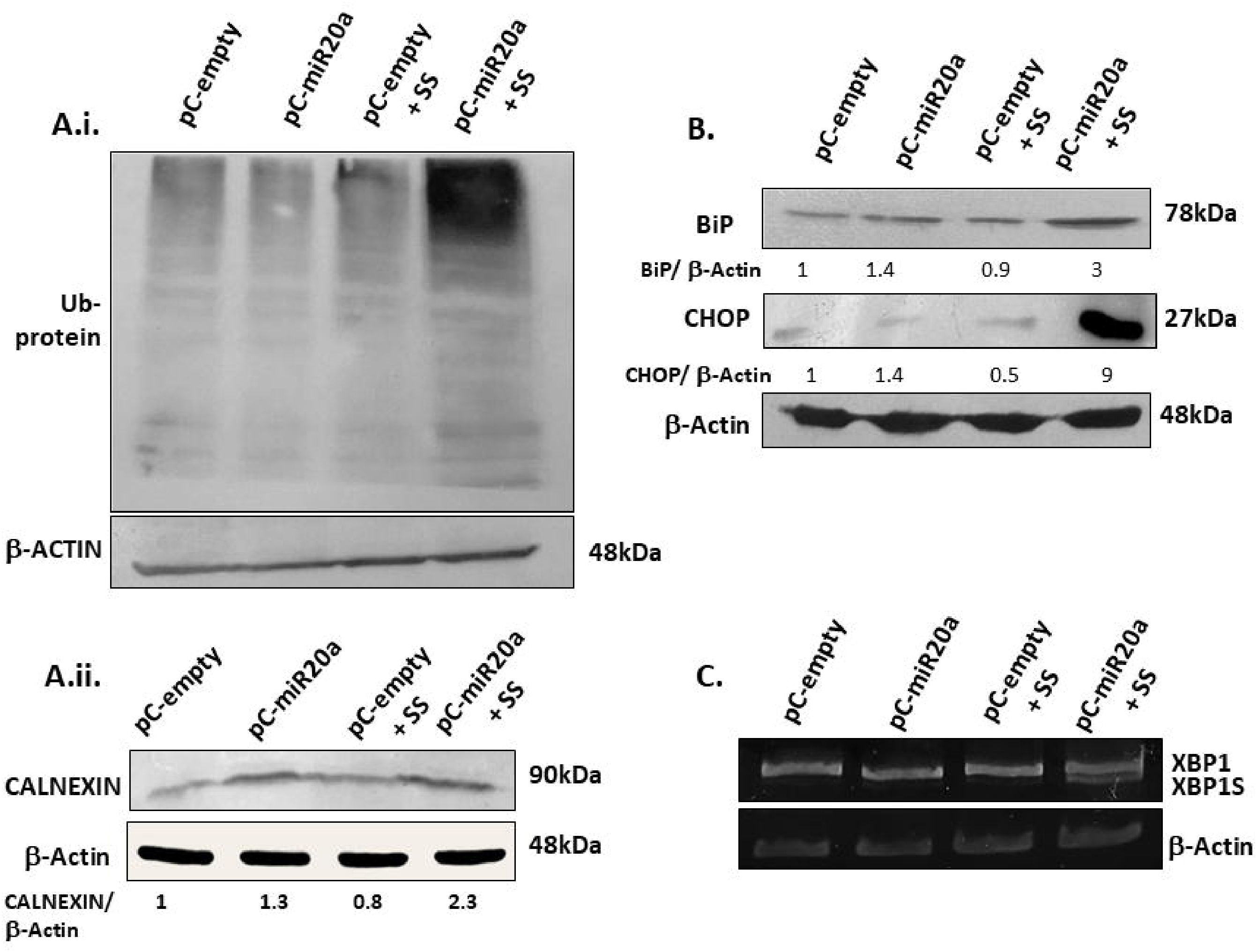
Activation of ER-stress is the effect of inhibition of serum starvation induced autophagy. (A.i) Ubiquitinated protein level was measured by western blotting using 50 µg of cellular protein taken from MCF-7 cells in four conditions: pC-empty, pC-miR-20a, pC-empty+SS and pC-miR-20a+SS and resolved in a 12% SDS-PAGE and blotted using ubiquitin specific primary antibody. β-Actin was used as loading control. (ii) Western blotting of calnexin protein level was measured by 50µg of cellular proteins, taken from MCF-7 cells kept in previous four conditions resolved in 10% SDS-PAGE and blotted with calnexin specific primary antibody and keeping β-Actin as a loading control. (B) BiP and CHOP protein levels were measured by western blotting using 50 µg of cellular protein taken from MCF-7 cells in four previous conditions, resolved in 10% SDS-PAGE and blotted with BiP and CHOP specific primary antibody and β-Actin was used as loading control. (C) ER-stress induced splicing of XBP-1 mRNA. Total RNA was extracted from MCF-7 cells and subjected to RT-PCR (as described in Experimental methodologies) where unspliced (XBP-1) and spliced (XBP-1s) form of XBP-1 mRNA expression was shown. β-Actin was used as loading control.

## Discussion

Starvation is one of the fundamental types of stress that can cause induction of autophagy [11]. Starvation-induced macroautophagy is thought of as an unselective and efficient bulk degradation process [32]. microRNAs (miRNAs) are becoming crucial fine-tuners of gene expression and are frequently found to be dysregulated in cancer [33]. This study is focused on the role of miR-20a overexpression in serum starvation induced autophagy and the fate of breast cancer cells, MCF-7. Here, we are trying to provide a mechanistic understanding of breast cancer cell death in microRNA-20a induced inhibition of autophagy by influencing proteostatic networks. Serum deprivation is known to activate the AMPK–mTOR signaling axis, leading to the induction of autophagy as an adaptive response to nutrient deficiency [34]. Many miRNAs were found to regulate autophagy in its various steps: induction, vesicle nucleation, elongation, autophagosome maturation and lysosome fusion [13]. In our case, miR-20a overexpressed cells showed suppressed autophagosome and autolysosome formation during serum starvation indicating interference of miR-20a with the early stages of autophagy initiation. We aimed to uncover the molecular mechanism underlying the miRNA-mediated inhibitory effect on autophagy initiation. *In silico* target prediction tools (TargetScan and miRDB) were employed, which revealed putative miR-20a binding sites within the 3′UTRs of several autophagy-related initiation genes, including *ATG14L, ULK1, ATG16L, FIP200, BECN1,* and *PTEN*. These genes constitute the upstream components of the autophagy initiation complexes and were upregulated during serum starvation induced autophagy. This study established that miR-20a overexpression along with the autophagy inducer (serum starvation) inhibits autophagic induction by downregulating the autophagy initiation genes, *ATG16L, ATG14L, ULK1, FIP200, BECLIN1* and *PTEN*. There is, however, a related study has already shown that miR-20a inhibits starvation-induced autophagy in MCF7/MDA-MB-231 cells and targets were BECN1, ATG16L1 and SQSTM1 [35] and another study reported miR-20a/20b targeting FIP200/RB1CC1 [36]. Additionally, GFP reporter assays confirmed direct binding of miR-20a to the 3′UTRs of *ATG14L* and *ULK1*, resulting in decreased GFP expression. Collectively, these findings establish that miR-20a directly targets and suppresses the expression of autophagy initiation genes, thereby impeding autophagy initiation under nutrient deprivation.

Functionally, the inhibition of autophagy by miR-20a had profound consequences for cell viability. Under normal conditions, autophagy support cancer cell survival by removing damaged proteins and organelles, preventing proteotoxic stress and energy homeostasis [1]. Serum-starved MCF-7 cells displayed high survival rates, reflecting the cytoprotective nature of autophagy [24]. In contrast, miR-20a-overexpression exhibited a dramatic reduction in viability. Additionally, when these miR-20a-overexpressing cells were serum starved, further decline in number of viable cells were observed. Those cells overexpressing miR-20a showed both apoptotic as well as non-apoptotic death, whereas miR-20a overexpressing serum-starved cells predominantly followed non-apoptotic pathway, distinguishing it from classical apoptosis and aligning more closely with proteotoxic, necrotic or other non-apoptotic cell death mechanisms [37]. Reports suggests that autophagy by serum starvation causes inhibition of apoptosis lead to cell survival [26], whereas, our results indicated that when miR-20a overexpressing cells were serum starved autophagic induction got inhibited leading to cellular death which mainly follow non-apoptotic pathways. This observation underscores the essential role of autophagy in cellular adaptation of MCF-7 cells to metabolic stress and illustrates that its inhibition by miR-20a renders cancer cells vulnerable to nutrient deprivation.

To look deep into the problem at cellular level, it was found that miR-20a mediated inhibition of serum starvation induced autophagy led to accumulation of misfolded and ubiquitinated proteins, signifying a probable collapse of cellular proteostasis [38]. Elevated levels of ubiquitin-conjugated proteins suggest that both the autophagy–lysosome and ubiquitin–proteasome systems were overloaded. This imbalance could have been triggered endoplasmic reticulum (ER) stress and activation of the unfolded protein response (UPR), as reflected by upregulation of ER-stress markers like, GRP78/BiP and CHOP. The appearance of the spliced form of XBP1 (XBP1s) was also observed. XBP1s translates to spliced XBP1 protein, a highly active transcription factor that activates expression of genes encoding chaperones and proteasomal components of the ER-associated degradation (ERAD) machinery [39]. The UPR is an adaptive signaling pathway that maintains ER homeostasis; however, under sustained stress, it can switch to a pro-death response [40]. In this case however, miR-20a overexpression in serum starved MCF-7 cells could cause inability of the cells to initiate autophagy which in turn could exacerbated ER stress, culminating in cellular death. This finding also revealed that a functional interplay between miR-20a, autophagy suppression and ER stress–induced cytotoxicity representing a novel regulatory axis that determines cell fate under metabolic stress conditions. Interestingly, when MCF-7 cells overexpressing miR-20a were not serum starved, only the level of chaperone protein, calnexin, was found to be expressed differentially suggesting miR-20a overexpression alone cannot trigger ER stress.

From a broader perspective, miR-20a belongs to the miR-17–92 cluster, a well-known oncogenic group frequently overexpressed in multiple cancers, including breast, lung, and lymphoma [41,42]. Members of this cluster have been implicated in regulating cell cycle progression, apoptosis, and autophagy [43,44]. By targeting autophagy initiation genes, miR-20a could provide tumor cells with a selective growth advantage under nutrient-rich conditions by preventing excessive self-digestion [1,45]. However, this same mechanism becomes detrimental when nutrient availability is limited, as inhibition of autophagy under starvation conditions impedes the cell’s ability to adapt and survive [46]. Therefore, the role of miR-20a in cancer appears context-dependent, potentially oncogenic during proliferation but tumor-suppressive during metabolic stress [47]. Understanding this dynamic regulation offers new insights into how cancer cells balance survival and death pathways in response to environmental fluctuations. Here, the ability of miR-20a to inhibit autophagy opens new avenues for therapeutic intervention. Targeting miR-20a or its downstream pathways could restore autophagic function and re-sensitize resistant cancer cells to chemotherapeutic agents or nutrient deprivation strategies. Alternatively, enforced expression of miR-20a in tumor that relies excessively on autophagy for survival may induce lethal proteotoxic stress, representing a potential strategy for selective tumor eradication. Thus, the modulation of miR-20a activity could serve as a double-edged therapeutic tool, depending on the metabolic and genetic context of the tumor microenvironment.

## Acknowledgments

We like to acknowledge the IPLS facility of University of Calcutta and Departmental facilities (DST-FIST and UGC-CAS) for instrumental supports. This work was supported by fund from University Grants Commission, India [UGCF.5-1/2015/CAS-I (SAP-II)].We acknowledge UGC and CSIR for providing the fellowship to S Ghosh, P Banerjee (RA)and S De respectively.

## Author Contributions

S Ghosh performed most of the experiments, statistical analysis and wrote the manuscript. P Banerjee and S De performed some of the experiments. S Sengupta conceived the idea and corrected the manuscript.

## Data Availability

All the raw data and material used in the published article are available.

## Abbreviations

ATG: Autophagy-related
miR: MicroRNA
UTR: Untranslated region
Ago2: Argonaute 2
RISC: RNAi induced silencing complex
IP: Immunoprecipitate

## References

1. Levine B, Kroemer G. Autophagy in the pathogenesis of disease. Cell. 2008;132(1):27–42. doi:10.1016/j.cell.2008.01.035

2. Mizushima N, Komatsu M. Autophagy: renovation of cells and tissues. Cell. 2011;147(4):728–741. doi:10.1016/j.cell.2011.10.026

3. Levine B, Yuan J. Autophagy in cell death: an innocent convict? J Clin Invest. 2005;115(10):2679–2688. doi:10.1172/JCI26390

4. Kroemer G, Levine B. Autophagic cell death: the story of a misnomer. Nat Rev Mol Cell Biol. 2008;9(12):1004–1010. doi:10.1038/nrm2529

5. Rubinsztein DC, Mariño G, Kroemer G. Autophagy and aging. Cell. 2011;146(5):682–695. doi:10.1016/j.cell.2011.07.030

6. Mizushima N, Levine B, Cuervo AM, Klionsky DJ. Autophagy fights disease through cellular self-digestion. Nature. 2008;451(7182):1069–1075. doi:10.1038/nature06639

7. White E. Deconvoluting the context-dependent role for autophagy in cancer. Nat Rev Cancer. 2012;12(6):401–410. doi:10.1038/nrc3262

8. Mulcahy Levy JM, Towers CG, Thorburn A. Targeting autophagy in cancer. Nat Rev Cancer. 2017;17(9):528–542. doi:10.1038/nrc.2017.53

9. Mizushima N. Autophagy: process and function. Genes Dev. 2007;21(22):2861–2873. doi:10.1101/gad.1599207

10. Klionsky DJ, Cregg JM, Dunn WA Jr, Emr SD, Sakai Y, Sandoval IV, Sibirny A, Subramani S, Thumm M, Veenhuis M, Ohsumi Y. A unified nomenclature for yeast autophagy-related genes. Dev Cell. 2003;5(4):539–545. doi:10.1016/S1534-5807(03)00296-X

11. Yang Z, Klionsky DJ. Eaten alive: a history of macroautophagy. Nat Cell Biol. 2010;12(9):814–822. doi:10.1038/ncb0910-814

12. Bartel DP. MicroRNAs: genomics, biogenesis, mechanism, and function. Cell. 2004;116(2):281–297. doi:10.1016/S0092-8674(04)00045-5

13. Frankel LB, Lund AH. MicroRNA regulation of autophagy. Carcinogenesis. 2012;33(11):2018–2025. doi:10.1093/carcin/bgs266

14. Calin GA, Sevignani C, Dumitru CD, Hyslop T, Noch E, Yendamuri S, Shimizu M, Rattan S, Bullrich F, Negrini M, Croce CM. Human microRNA genes are frequently located at fragile sites and genomic regions involved in cancers. ProcNatlAcadSci U S A. 2004;101(9):2999–3004. doi:10.1073/pnas.0307323101

15. Zhai Z, Wu F, Dong F, Chuang AY, Messer JS, Boone DL, Kwon JH. Human autophagy gene ATG16L1 is post-transcriptionally regulated by MIR142-3p. Autophagy. 2014;10(3):468–79. doi:10.4161/auto.27553.

16. Ucar A, Gupta SK, Fiedler J, Erikci E, Kardasinski M, Batkai S, et al. The miRNA-212/132 family regulates both cardiac hypertrophy and cardiomyocyte autophagy. Nat Commun. 2012;3:1078. doi:10.1038/ncomms2090.

17. Zhu H, Wu H, Liu X, Li B, Chen Y, Ren X, Liu CG, Yang JM. Regulation of autophagy by a Beclin 1–targeted microRNA, miR-30a, in cancer cells. Autophagy. 2009;5(6):816–823. doi:10.4161/auto.9064

18. Meng F, Henson R, Wehbe-Janek H, Ghoshal K, Jacob ST, Patel T. MicroRNA-21 regulates PTEN expression in human hepatocellular cancer. Gastroenterology. 2007;133(2):647–658. doi:10.1053/j.gastro.2007.05.022

19. Shan C, Chen X, Cai H, Hao X, Li J, Zhang Y, Gao J, Zhou Z, Li X, Liu C, Li P, Wang K. The Emerging Roles of Autophagy-Related MicroRNAs in Cancer. Int J Biol Sci. 2021;17(1):134-150. doi:10.7150/ijbs.50773.

20. Huang J, Wu J, Zhang Y, Zhang X, Zhou Y, Chen Y. MicroRNA regulation of autophagy via targeting FIP200 and ATG13. Cell Signal. 2013;25(1):123–130. doi:10.1016/j.cellsig.2012.09.009

21. Chen Y, Liu X, Du W, Ma J, Li H, Sun C. miR-152 and miR-129 regulate autophagy by targeting ATG14. BiochemBiophys Res Commun. 2013;435(3):403–409. doi:10.1080/15548627.2015.1009781

22. Guo L, Zhao J, Qu Y, Yin R, Gao Q, Ding S, Zhang Y, Wei J, Xu G.microRNA-20a inhibits autophagic process by targeting ATG7 and ATG16L1 and favors mycobacterial survival in macrophage cells.Front Cell Infect Microbiol. 2016 Oct 18;6:134. doi:10.3389/fcimb.2016.00134. PMID:27803889; PMCID:PMC5067373.

23. Korolchuk VI, Menzies FM, Rubinsztein DC. Mechanisms of cross-talk between the ubiquitin–proteasome and autophagy–lysosome systems. FEBS Lett. 2010;584(7):1393– 1398. doi:10.1016/j.febslet.2009.12.047

24. Dikic I. Proteasomal and autophagic degradation systems. Annu Rev Biochem. 2017;86:193–224. doi:10.1146/annurev-biochem-061516-044908

25. Devoy A, Soane T, Welchman R, Mayer RJ. The ubiquitin-proteasome system and cancer. Essays Biochem. 2005;41:187–203. doi:10.1042/EB0410187. PMID:16250906.

26. Deshaies RJ. Proteotoxic crisis, the ubiquitin–proteasome system, and cancer therapy. BMC Biol. 2014;12:94. doi:10.1186/s12915-014-0094-0

27. Hetz C, Papa FR. The unfolded protein response and cell fate control. Mol Cell. 2018 Jan 18;69(2):169–181. doi:10.1016/j.molcel.2017.06.017.

28. Tabas I, Ron D. Integrating the mechanisms of apoptosis induced by endoplasmic reticulum stress. Nat Cell Biol. 2011;13(3):184–190. doi:10.1038/ncb0311-184

29. De S, Das S, Sengupta S. Involvement of HuR in the serum starvation induced autophagy through regulation of Beclin1 in breast cancer cell-line, MCF-7. Cell Signal. 2019;61:78–85. doi:10.1016/j.cellsig.2019.05.008

30. De S, Das S, Mukherjee S, Das S, Sengupta S. Establishment of twist-1 and TGFBR2 as direct targets of microRNA-20a in mesenchymal to epithelial transition of breast cancer cell-line MDA-MB-231. Exp Cell Res. 2017;361(1):85–92. doi:10.1016/j.yexcr.2017.10.005

31. Niranjanakumari S, Lasda E, Brazas R, Garcia-Blanco MA. Reversible cross-linking combined with immunoprecipitation to study RNA–protein interactions in vivo. Methods. 2002;26(2):182–190. doi:10.1016/S1046-2023(02)00021-X

32. Mizushima N, Levine B. Autophagy in mammalian development and differentiation. Nat Cell Biol. 2010;12(9):823–830. doi:10.1038/ncb0910-823

33. Iorio MV, Croce CM. MicroRNA dysregulation in cancer: diagnostics, monitoring and therapeutics. EMBO Mol Med. 2012;4(3):143–159. doi:10.1002/emmm.201100209

34. Kim J, Kundu M, Viollet B, Guan KL. AMPK and mTOR regulate autophagy through direct phosphorylation of Ulk1. Nat Cell Biol. 2011;13(2):132–141. doi:10.1038/ncb2152

35. Liu L, He J, Wei X, Wan G, Lao Y, Xu W, Li Z, Hu H, Hu Z, Luo X, Wu J, Xie W, Zhang Y, Xu N. MicroRNA-20a-mediated loss of autophagy contributes to breast tumorigenesis by promoting genomic damage and instability. Oncogene. 2017 Oct 19;36(42):5874–5884. doi:10.1038/onc.2017.193.

36. Li S, Qiang Q, Shan H, Shi M, Gan G, Ma F, Chen B. MiR-20a and miR-20b negatively regulate autophagy by targeting RB1CC1/FIP200 in breast cancer cells. Life Sci. 2016;147:143–152. doi:10.1016/j.lfs.2016.01.044.

37. Lum JJ, Bauer DE, Kong M, Harris MH, Li C, Lindsten T, et al. Growth factor regulation of autophagy and cell survival in the absence of apoptosis. Cell. 2005;120(2):237–248. doi:10.1016/j.cell.2004.12.032

38. Ciechanover A, Kwon YT. Protein quality control by molecular chaperones in neurodegeneration. Front Neurosci. 2017;11:185. doi:10.3389/fnins.2017.00185

39. Yoshida H, Matsui T, Yamamoto A, Okada T, Mori K. XBP1 mRNA is induced by ATF6 and spliced by IRE1 in response to ER stress. Cell. 2001;107(7):881–891. doi:10.1016/S0092-8674(01)00611-0

40. Ron D, Walter P. Signal integration in the endoplasmic reticulum unfolded protein response. Nat Rev Mol Cell Biol. 2007;8(7):519–529. doi:10.1038/nrm2199

41. He L, Thomson JM, Hemann MT, et al. A microRNA polycistron as a potential human oncogene. Nature. 2005;435(7043):828–833. doi:10.1038/nature03552

42. Mendell JT. miRiad roles for the miR-17-92 cluster in development and disease. Cell. 2008;133(2):217–222. doi:10.1016/j.cell.2008.04.001

43. Olive V, Bennett MJ, Walker JC, et al. miR-19 is a key oncogenic component of the miR-17-92 cluster. Nature. 2009;460(7254):106–110. doi:10.1038/nature08127

44. Mogilyansky E, Rigoutsos I. The miR-17/92 cluster: a comprehensive update on its genomics, genetics, functions and increasingly important and numerous roles in health and disease. Cell Death Differ. 2013;20(12):1603–1614. doi:10.1038/cdd.2013.139

45. Li X, Wang Y, Zhang J, et al. MicroRNA-20a regulates autophagy-related gene expression in cancer cells. Oncotarget. 2016;7(23):35303–35314. doi:10.18632/oncotarget.9256

46. Wu Q, Chen M, Yang L, et al. miR-20a targets ULK1 to modulate autophagy in cancer. Mol Cancer. 2017;16(1):68. doi:10.1186/s12943-017-0648-y

47. Yang Y, Liu Z, Wang F, et al. Targeting microRNA-20a sensitizes cancer cells to chemotherapy. Cancer Lett. 2018;432:131–141. doi:10.1016/j.canlet.2018.05.013

